# Functions of the SKA Protein Complex in Chromosome Movement and Cell Cycle Regulation in Mitosis

**DOI:** 10.64898/2026.12.07.772050

**Authors:** Ashleigh A Adkins, John R Daum, Gary J Gorbsky

## Abstract

During mitosis, the spindle checkpoint prevents anaphase onset until each chromosome achieves proper kinetochore-microtubule attachments. Once silenced, the Anaphase Promoting Complex/Cyclosome drives sister chromatid separation. The Spindle and Kinetochore Associated (SKA) complex concentrates at kinetochores and is critical to mitotic progression, yet its proposed functions in chromosome movement and mitotic cell cycle control remain controversial. Here we use CRISPR/Cas9-engineered HeLa cells harboring a homozygous SKA1 degron to induce acute SKA degradation in mitosis. We demonstrate that loss of SKA function does not significantly impair chromosome congression but leads to a delay at metaphase followed by cohesion fatigue, the asynchronous separation of sister chromatids. MPS1 inhibition drives SKA1 depleted cells into anaphase, where poleward velocities of sister chromatids are slower compared to controls. Our results indicate that the primary function of the SKA complex is through suppression of the spindle checkpoint, resolving a persistent controversy in the field, and establishing SKA as an essential modulator of the metaphase to anaphase transition.

**Summary Statement:** Acute SKA1 depletion induces a prolonged metaphase arrest followed by cohesion fatigue. Loss of SKA1 does slightly impact mitotic chromosome movements during congression and anaphase. However, SKA’s primary role is facilitating the inhibition of the spindle checkpoint at metaphase.

## Introduction

Accurate cell cycle regulation is critical for maintaining genomic stability across the ∼330 billion cells that the human body produces daily (Sender and Milo, 2021). Failures in regulation result in an improper loss or gain of chromosomes, also known as aneuploidy, a driver of tumorigenesis (Mussachio, 2015;Potapova and Gorbsky, 2017). To prevent mitotic regulation errors, eukaryotic cells rely on the spindle checkpoint (also termed the spindle assembly checkpoint and the mitotic checkpoint), a surveillance mechanism that restrains anaphase onset until all kinetochores achieve proper bipolar attachment to spindle microtubules (Zhang et al., 2020). Spindle checkpoint signaling is maintained in early mitosis by kinetochores lacking proper attachment or mechanical tension with mitotic spindle microtubules (McAinsh and Kops, 2023). The checkpoint signaling cascade operates through the inhibition of the Anaphase-Promoting Complex/Cyclosome (APC/C), a multi-subunit E3 ubiquitin ligase needed for progression from metaphase to anaphase (Nilsson et al., 2008). The inhibitory signal originates at the outer kinetochore protein, KNL1, which acts as part of the scaffold for the assembly of the mitotic checkpoint complex (MCC) (Lara-Gonzalez et al., 2021).

The MCC is composed of four components: MAD2, BUBR1, BUB3, and Cdc20. It is the primary effector of spindle checkpoint signaling. Its assembly initiates at KNL1 where the improper or lack of attachment is detected through MPS1-dependent phosphorylation of KNL1 MELT motifs (Fang, 2002). These phosphorylated MELT motifs facilitate the recruitment of BUB3 and BUB1 to form a platform that subsequently recruits BUBR1 (Sudakin et al., 2001;Fang, 2002;Tang et al., 2004). In parallel, MAD1 binds a closed, active form of MAD2 through the swiveling of its C terminal region and MPS1 phosphorylations to establish a MAD1–MAD2 dimer that can later catalyze the conversion of cytosolic, inactive MAD2 into its active form to be incorporated into the MCC through its binding to BubR1 and Bub3 (Tipton et al., 2011;Fischer et. Al., 2022). This subcomplex uses degron-mimicking sequences located within the BubR1/MAD2 region to sequester Cdc20 and comprise the complete MCC, which effectively prevents Cdc20 from targeting the APC/C to its anaphase and mitotic exit substrates, Securin and Cyclin B (Lara-Gonzalez et al., 2021). MCC production ceases and pre-existing complexes are disassembled once proper attachment and tension are achieved to allow for APC/C activation. The APC/C catalyzes ubiquitylation and subsequent degradation of Securin and Cyclin B triggering anaphase onset and exit from mitosis. While the events that govern MCC assembly are well understood, the molecular mechanisms that coordinate stable kinetochore-microtubule attachment with spindle checkpoint silencing remain incompletely defined. Failure to induce timely inactivation of the spindle checkpoint at metaphase leads to a prolonged mitotic arrest and chromosome missegregation (Sapkota et al., 2018).

The Spindle and Kinetochore Associated (SKA) complex, a heterotrimer composed of SKA1, SKA2, and SKA3 subunits, is uniquely positioned to coordinate these processes. The SKA complex localizes to kinetochores following nuclear envelope breakdown and maximally accumulates at kinetochores during metaphase, coinciding temporally with silencing of the spindle checkpoint (Sivakumar et al., 2014). Structurally, the SKA complex is organized such that SKA3 binds to the Ndc80 kinetochore complex through Cdk1 phosphorylation of its essential C-terminal segment (Zhang et al., 2017,2020;Daum et al., 2026;Niu et al., 2026 Preprint;Zhou et al., 2026 Preprint), while SKA2 acts primarily as a structural component of the SKA complex. (Jeyaprakash et al., 2021). The SKA1 subunit binds through its C-terminal winged-helix domain (Abad et al., 2014) to the interdimer interface on the adjacent protofilament (Niu et al., 2026 Preprint;Zhou et al., 2026 Preprint). Through these interactions, the SKA Complex provides a supplementary bridge between Ndc80 complex and the microtubule lattice (Niu et al., 2026 Preprint;Zhou et al., 2026 Preprint). Although it is critically accumulated at the kinetochore-microtubule interface, the precise functions of the SKA complex during mitosis remain both unclear and controversial.

Based on this coupling role, some investigators have proposed that the SKA complex primarily acts as a mechanical stabilizer of kinetochore-microtubule attachment to facilitate prometaphase chromosome movements toward alignment at the metaphase plate (Gaitanos et al., 2009; Raaijmakers et al., 2009; Welburn et al., 2009; Auckland et al., 2017). In contrast, our previous studies showed that SKA depletion via RNAi had minimal effects on prometaphase chromosome movement but instead caused an abnormally prolonged metaphase, culminating in cohesion fatigue, and failure to progress to normal anaphase (Daum et al., 2011; Gorbsky, 2013; Sivakumar et al., 2014). Cohesion fatigue is the asynchronous and inappropriate pulling apart of sister chromatids during metaphase arrest and leads to cell death and/or chromosome instability (Daum et al., 2011;Gorbsky et al., 2013). Further, we established that the SKA1 C-terminal region mediates kinetochore recruitment of protein phosphatase 1 (PP1), which plays a central role in extinguishing the spindle checkpoint and inducing anaphase onset (Sivakumar et al., 2016). These findings demonstrated that the SKA complex plays an important regulatory role in mitotic progression rather than serving solely as a mechanical facilitator of chromosome movement.

One barrier to resolving the functions of the SKA complex has been the dependence on RNAi-mediated depletion assays, which may suffer from imprecise timing of and/or incomplete protein loss that can generate heterogeneous phenotypes. Indeed, prior studies that reported chromosome movement defects frequently noted partial depletion challenges and mixed populations of both aligned and misaligned cells in fixed cell assays (plate (Hanisch et al., 2006;Gaitanos et al., 2009; Raaijmakers et al., 2009; Welburn et al., 2009; Auckland et al., 2017). Other potential technical limitations include off-target effects of RNAi coupled with lack of rescue experiments, confusing alignment defects with cohesion fatigue by reliance on samples fixed and examined at a single time point, and the tendency of metaphase-arrested cells to rotate leading to en face views of metaphase cells being misidentified as failed alignments. These experimental limitations and phenotype misinterpretations have resulted in conflicting models of SKA complex function and prevented a clear understanding of its direct contributions to chromosome movement, checkpoint signaling, or both mitotic processes.

To combat this challenge, we use a CRISPR/Cas9-engineered HeLa cell line expressing a homozygous knock-in EGFP-3xFLAG-dTAG-SKA1. We chose HeLa cells because nearly all previous manipulations of the SKA complex in vivo have been performed in HeLa. The dTAG gene insertion generates an endogenous SKA1 protein fused to an FKBP12^F36V^ mutant domain in which the F36V mutation creates a hydrophobic binding pocket recognizable by dTAG molecules (Nabet et al., 2018). When these molecules are present, they function as a molecular glue, simultaneously binding the FKBP12^F36V^ mutant domain on one end and the endogenous CRL4^VHL^ E3 ubiquitin ligase complex on the other (Nabet et al., 2020). With dTAG molecule-induced coupling of the E3 ubiquitin ligase and degron-tagged SKA1, rapid polyubiquitination and proteasomal degradation of SKA1 is triggered. This approach enabled rapid, near-complete degradation of SKA1 and inactivation of the SKA complex under tight temporal control.

Here we report that upon SKA complex inactivation, chromosomes align normally at the metaphase plate. Cells undergo a prolonged metaphase arrest followed by cohesion fatigue. When anaphase is induced by chemically overriding the spindle checkpoint, chromatids separate and move successfully to the poles, albeit at a slightly reduced rate.

## Results and Discussion

Utilizing services contracted with ExpressCells Inc (Philadelphia, PA), HeLa cells were subjected to CRISPR/Cas9-mediated editing to insert an EGFP-3xFLAG-dTAG coding sequence at the N-termini of the endogenous SKA1 loci. This resulted in a heterogeneous pool of cells with varying degrees of incorporation of the EGFP-3xFLAG-dTAG cassette at SKA1 alleles. To isolate isogenic clones with a homozygous knock-in of the EGFP-3xFLAG-dTAG-SKA1 insert, we carried out single cell cloning. Individual clones were screened through allelic PCR. A clone with insertions of the EGFP-3xFLAG-dTAG cassette at all SKA1 alleles was identified and characterized for downstream analyses.

The clonal EGFP-3xFLAG-dTAG-SKA1 HeLa cell line showed efficient and near-complete SKA1 degradation following treatment with dTAG ligands. FLAG-SKA1 levels were assessed through both western blotting and quantitative immunofluorescence assays to provide confirmation of SKA1 depletion within both population-level and single-cell resolution. Western blot analysis demonstrated specific, rapid depletion of FLAG-SKA1 after 6 hours of dTAGV-1 and dTAG-13 treatment (Figure 1A), with quantification revealing an average reduction of ∼98% in SKA1 protein levels relative to cells containing the SKA1 degron that were not treated with d-TAG (Figure 1A). This degree of SKA degradation was achieved through the combination of two structurally different ligands, dTAGV-1 and dTAG-13, which both engage the FKBP12^F36V^ mutant domain to recruit the CRL4^VHL^ E3 ubiquitin ligase (Nabet et al., 2018, 2020) and thus trigger proteasomal degradation of SKA1. Quantitative immunofluorescence further validated acute loss of the subunit as FLAG-SKA1 levels were near-undetectable in cells treated with dTAGV-1/13 (Figure 1B). The efficient depletion seen across both assays confirms that the functionally essential kinetochore-localized pool is acutely eliminated following dTAGV-1/dTAG-13 treatment.

**Figure 1.**
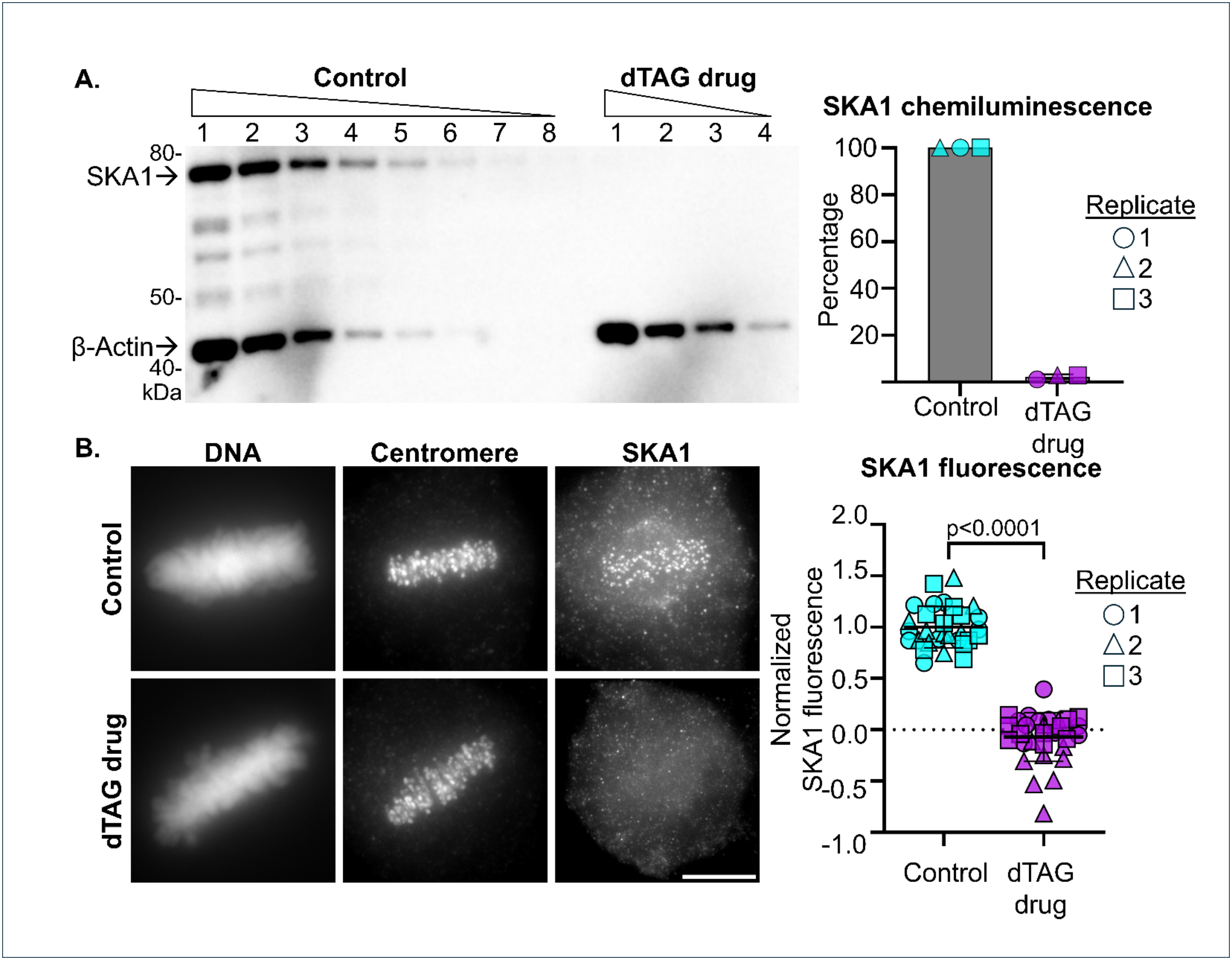
SKA1 undergoes near-complete knockdown following dTAG-mediated degradation. (A) Western blot of whole cell extracts from untreated and dTAG-treated EGFP-3xFLAG-dTAG-SKA1 HeLa cells. Each blot was probed with anti-FLAG to identify SKA1 and with anti-β-Actin to serve as a loading control. Scatter plot demonstrating residual FLAG-SKA1 protein levels normalized to β-Actin in untreated and dTAG-treated cells across three biological replicates (n=3, symbols denote individual replicates). (B) Immunofluorescence panels of untreated and dTAG treated cells stained with anti-FLAG to visualize SKA1 and CREST to mark centromeres. DAPI was used to visualize chromatin and to identify metaphase cells. Scale bar indicates 10 µm. FLAG-SKA1 signal, normalized to CREST across three biological replicates, is quantified in the scatter plot (n=10 per replicate and symbols denote each replicate). Statistical significance was assessed using a Mann-Whitney U test (p<0.0001).

This level of depletion overcomes a significant limitation in prior RNAi-based studies where the presence of residual protein and incomplete loss of SKA function made interpretation of phenotypic outcome challenging. The acute, temporally controlled degradation of SKA1 achieved through the dTAG system ultimately provides an unambiguous method to analyze the direct consequences of SKA complex function throughout mitosis.

To assess the prominent mitotic phenotype upon acute SKA1 depletion, live-cell imaging was conducted in the presence and absence of dTAGV-1/dTAG-13 treatment.

Cells were monitored from nuclear envelope breakdown (NEB) to phenotypic outcome (Figure 2A) with each cell classified into one of four possible phenotypic outcomes: normal mitotic progression, delayed mitotic progression, cohesion fatigue, or cell death. Time-lapse images acquired over 5-minute intervals further confirm proper kinetochore-microtubule attachments with unperturbed metaphase alignment in both untreated and dTAG-treated cells (Figure 2A). To ensure that the phenotypes observed were not due to off target effects of the dTAG drugs, we compared HeLa cells lacking the EGFP-3xFLAG-dTAG insert with those containing it. Unmodified HeLa cells lacking the dTAG construct proceeded through mitosis as expected regardless of treatment and showed no effects from the dTAGV-1/dTAG-13 ligands (Figure 2B). SKA1 degron cells, not treated with dTAG drugs, also underwent predominantly normal mitotic progression, validating that the integration of the construct does not create an overwhelming mitotic burden (Figure 2B). A small fraction (∼2%) of untreated SKA1-degron cells underwent cohesion fatigue in the absence of dTAG treatment, potentially reflecting low-level mitotic stress induced by the genomic integration of the construct. Following dTAGV-1/dTAG13 treatment, SKA1 degron cells primarily experienced a prolonged metaphase arrest followed by cohesion fatigue (Supplementary Video 1) with an average of 92% experiencing this phenotype (Figure 2B and 2C). The high uniformity of this phenotype contrasts with the more heterogenous results outlined in several previous RNAi-based studies, indicating improved depletion consistency through the dTAG system. The consistency of the cohesion fatigue phenotype upon acute SKA1 degradation provides compelling evidence that SKA is required for efficient progression from metaphase to anaphase. These findings support previous work illustrating SKA1’s recruitment of protein phosphatase 1 (PP1), (Sivakumar et al., 2016) which is likely involved in promoting spindle checkpoint silencing and decreased MCC production at kinetochores. In the absence of the SKA complex, PP1 recruitment to kinetochores is impaired, checkpoint silencing fails, and cells are driven to cohesion fatigue as a consequence of the sustained metaphase arrest. The predominant cohesion fatigue phenotype observed here therefore supports the terminal cellular consequence of this failure to silence the spindle checkpoint and further informs the debate regarding the functions of the SKA complex.

**Figure 2.**
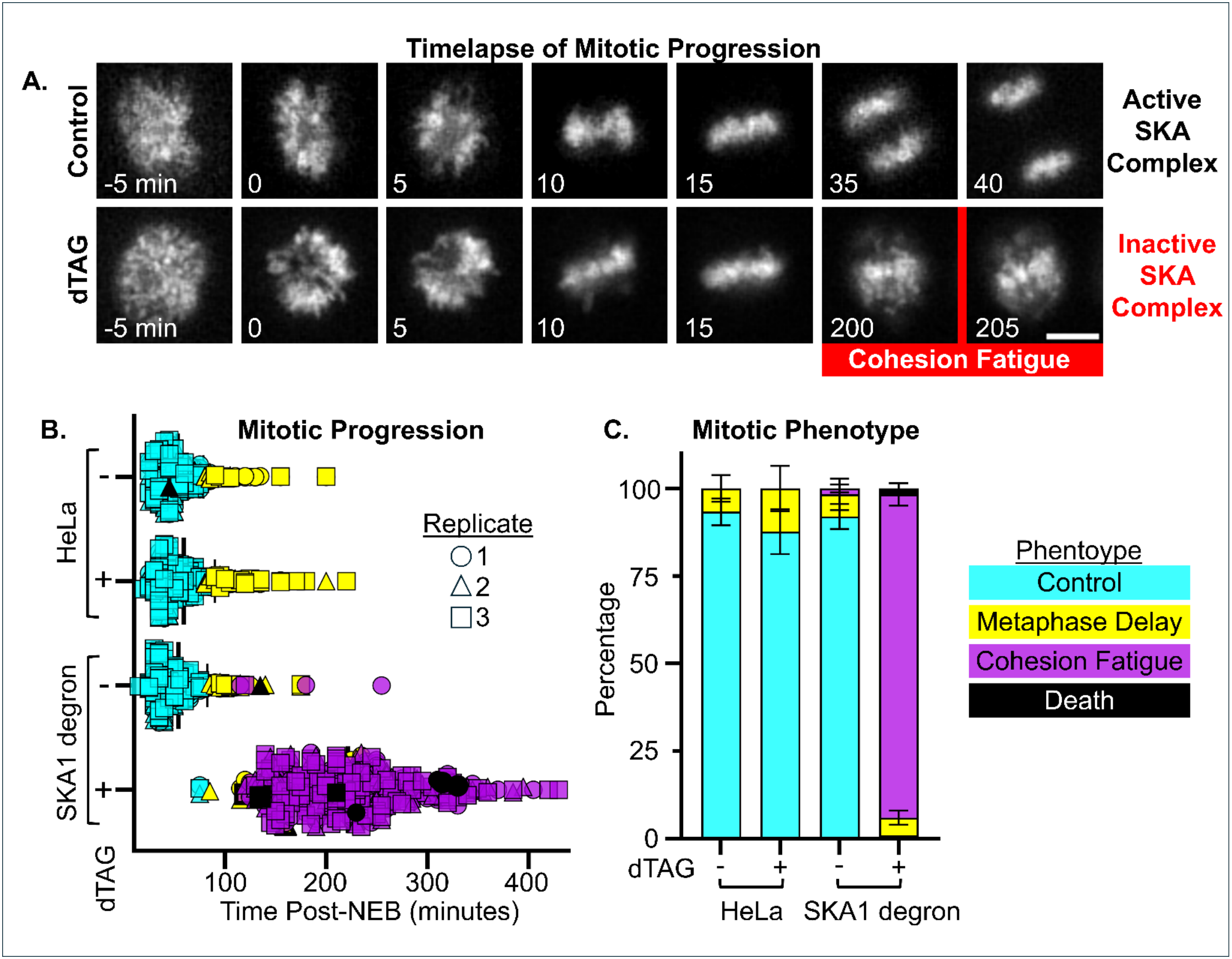
Loss of SKA function shifts mitotic outcomes towards cohesion fatigue. (A) Live cell time-lapse fluorescence imaging of chromatin marker tracking mitotic progression from NEB to mitotic exit in control (top) and dTAG-treated (bottom) HeLa EGFP-3xFLAG-dTAG-SKA1 (SKA1 degron) cells. The red box highlights the cohesion fatigue phenotype almost exclusively observed in dTAG-treated SKA1 degron cells. Scale bar indicates 10 µm. (B) Horizontal scatter plot displaying elapsed time from NEB to mitotic phenotype outcome for individual cells in cell lines under the following color-coded conditions: normal progression (cyan), metaphase delay (yellow), cohesion fatigue (purple), and death (black). Data include three biological replicates (n=100 cells per replicate; symbols denote each replicate). (C) Stacked bar graph exhibiting the percentage of cells that experience each phenotypic outcome in cell lines under the indicated conditions. Data displays the mean ± standard deviation of three biological replicates (n=100 per replicate).

Given this profound block in anaphase onset, chromosome motility dynamics were analyzed through further live cell imaging to determine to what degree the SKA complex additionally contributes to the movement of chromosomes.

Monitoring chromatid movements via fluorescence timelapse imaging revealed that SKA1-depleted cells achieved an organized, metaphase alignment identical to untreated control cells (Figure 3A). To quantify chromosome movements, the time elapsed from NEB to metaphase plate formation was measured. On average, 96% of control cells reached metaphase alignment and did so within 15 minutes while 95% of SKA-depleted cells reached alignment at an average of 16 minutes, exhibiting a slight but not statistically significant delay in the SKA1-depleted cells (Figure 3B). If SKA complex played a major role in chromosome movement, we would expect that anaphase chromosome movements would be significantly impaired. To test chromosome movement in anaphase, we observed control or SKA1 depleted cells from early prometaphase to metaphase to ensure that prolonged metaphase arrest would not affect our results. We then added Reversine, an inhibitor of MPS1 kinase to override the spindle checkpoint and induce anaphase. Using cells harboring the dTAG insert, we compared normal anaphase in the absence of dTAG drugs, Reversine-induced anaphase in the absence of dTAG drugs and Reversine-induced anaphase in dTAG drug-induced SKA1-depleted cells (Figure 3C, Supplementary Figure 1A and 1B). Anaphase chromosome movement in SKA1-depleted cells occurred successfully (Supplementary Video 2), albeit with a slightly reduced velocity that did reach significance (Figure 3D). Notably, reversine-treated control cells also experienced reduced velocity compared to untreated control cells. MPS1 is known to have roles beyond spindle checkpoint signaling such that MPS1 inhibition may impact kinetochore-microtubule attachment stability and spindle dynamics (Santaguida et al., 2010; Dou et al., 2015). These findings support the notion that the SKA complex plays a relatively minor role in potentiating chromosome movement in prometaphase or anaphase. Rather, the major function of the SKA complex is promotion of anaphase onset through inhibition of spindle checkpoint signaling. This is consistent with the interpretation with recent findings that loss of SKA function can be rescued when the spindle checkpoint is partially defective through the loss of TRIP13 expression (Schoot Uiterkamp et al., 2026). Thus, our findings provide further evidence that the SKA complex’s critical function is intrinsically tied to the modulation of the spindle checkpoint rather than kinetochore function in the movements of chromosomes in prometaphase and anaphase.

**Figure 3.**
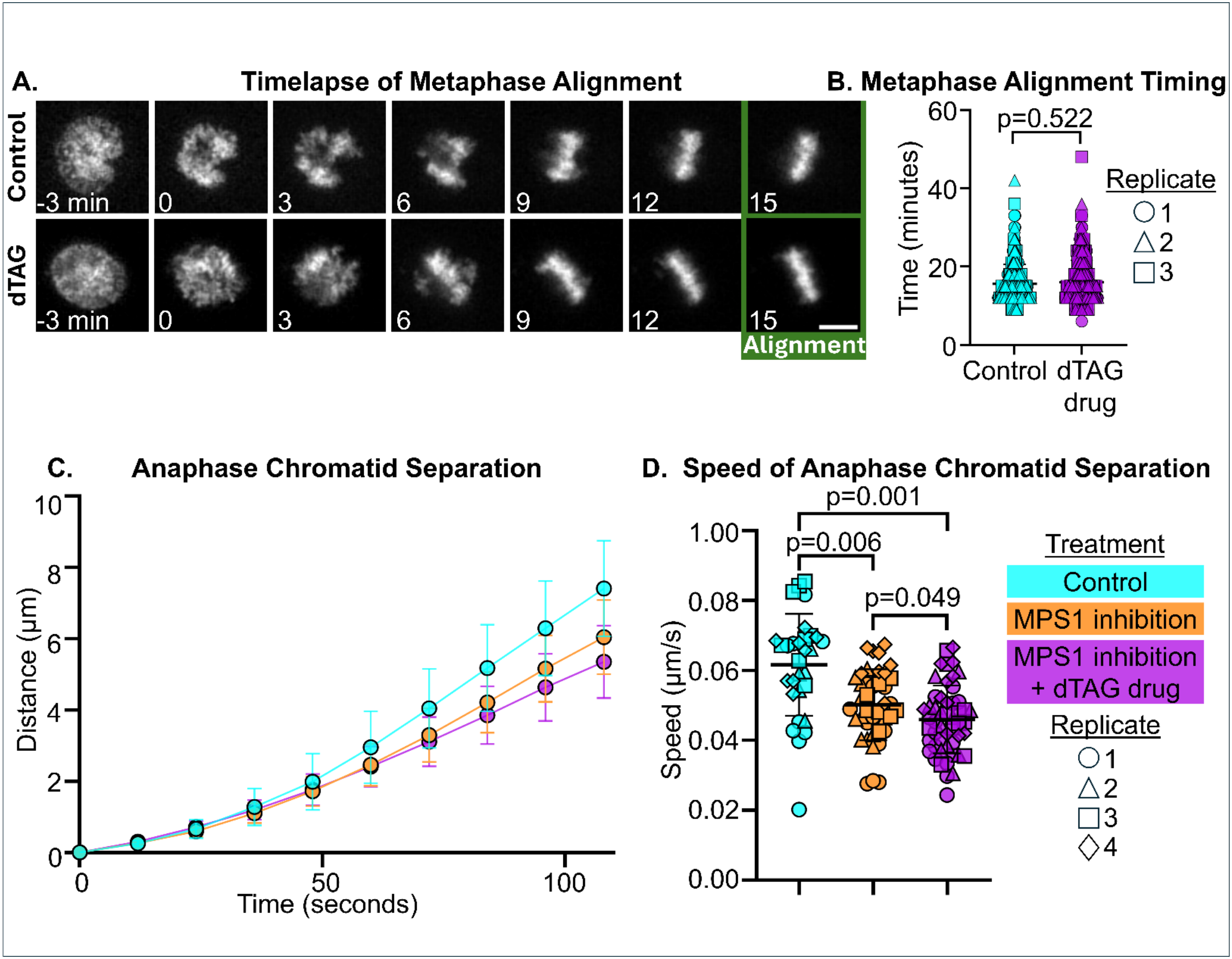
The SKA complex is not essential for prometaphase chromosome congression and anaphase poleward movement. (A) Representative time-lapse images of SPY-650 stained chromosomes progression to the metaphase plate over 3-minute intervals. Nuclear envelope breakdown (t=0) through metaphase alignment (t=15) is displayed in both untreated (top) and dTAG-treated (bottom) EGFP-3xFLAG-dTAG-SKA1 HeLa cells. Cells with dTAG treatment were given 1 µm dTAGV-1/dTAG-13 for 6 hours prior to imaging. The green box exhibits the frame at which an aligned metaphase plate was attained. Scale bar indicates 10 µm. (B) Scatter plot displaying the time elapsed following NEB to metaphase alignment in untreated and dTAG-treated cells across three biological replicates (n=100 cells per replicate, symbols denote each replicate). Statistical comparison done through a Mann-Whitney U test. (C) XY plot displaying the average distance between sister chromatids over time following MPS1-inhibition in untreated, Reversine treated, and Reversine plus dTAG treated cells. Cells treated with 1 µm Reversine. Each point represents the mean ± SD of four biological replicates for each condition. (D) Scatter plot demonstrating the speed of sister chromatid separation under the outlined treatments across four biological replicates (replicate 1, n=9 for untreated, n=12 for MPS1 inhibition, and n=17 for MPS1 inhibition combined with dTAG drug; replicate 2, n=5 for untreated, n=11 for MPS1 inhibition, and n=12 for MPS1 inhibition combined with dTAG drug; replicate 3, n=8 for untreated, n=8 for MPS1 inhibition, and n=11 for MPS1 inhibition combined with dTAG drug; replicate 4, replicate 1, n=8 for untreated, n=9 for MPS1 inhibition, and n=11 for MPS1 inhibition combined with dTAG drug). Speed shown was calculated from anaphase onset (t=0) to 84 seconds. Symbols denote each replicate. Statistical comparison done through a Welch’s t-test.

## Materials and Methods

### Cell Line Development and Clonal Selection

HeLa cells containing an EGFP-3xFLAG-dTAG construct upstream of the SKA1 locus were developed by contracting with Expresscells which used CRISPR/Cas9-mediated insertion. Cells were subjected to selection by blasticidin resistance and sorting through GFP-based fluorescence. The resulting pool suggested that only a subset of cells harbored the allelic incorporation of the construct necessary to acutely deplete SKA1 upon dTAGV-1 (Tocris, 6914) and dTAG-13 (Sigma-Aldrich, SML2601). To isolate homozygous clonal cell lines, cells were cloned into 24-well plates by limiting dilution. After 12 days, colonies were trypsinized and expanded into 12.5 cm^2^ flasks. Genomic DNA was extracted from the expanded colonies with a NEB Monarch Spin gDNA Extraction Kit (NEB, T3010S). Clones were screened by PCR using Phusion High-Fidelity DNA Polymerase (NEB, M0530S) on the genomic DNA with primers SKA1 F1 (5’-GGGTTGGATGCTTTAGACCCT-3’) and SKA1 R2 (5’-AAGCAGGCTCTAAGATGGGTT-3’) which flank the CRISPR insertion site. They were marked positive if they exhibited a product of the expected size for the EGFP-3XFLAG-dTAG insertion and no endogenous length product. The insertions were not verified through sequencing. One clone was used in subsequent experiments.

### Western Blotting

To induce SKA1 degradation, 1 µm dTAGV-1/dTAG-13 was added for 6 hours prior to the start of all downstream assays. Control cells were treated with DMSO. Depletion time selected based on live cell imaging where cells treated for 6 hours showed little to no anaphase entry. Western blotting was utilized to confirm this timepoint. HeLa EGFP-3xFLAG-dTAG-SKA1 cells were lysed in extraction buffer (20 mM Tris-HCl pH 7.7, 100 mM KCL, 50 mM sucrose, 1 mM MgSO_4_, 0.1 mM CaCl_2_, 0.5% TritonX-100) with the addition of protease inhibitor cocktail (Sigma-Aldrich P8340), 1mM DTT, and 50 U/ml Benzonase (Santa Cruz, SC-202391). Extracts were combined with 4X NuPAGE BOLT loading buffer (Invitrogen, NP0007) and a final concentration of 25 mM TCEP (GoldBio, TCEP5). Samples were resolved by SDS-PAGE on Bolt 4-12% Bis-Tris Plus gels (Fisher Scientific, NW04127BOX) and transferred to 0.45 µm low-fluorescence PVDF membranes in low-SDS Towbin Buffer (25 mM Tris,192 mM glycine, 0.005% SDS, 10% methanol) at 12V for 75 minutes at 4°C. The membranes were blocked in 5% w/v non-fat dry milk (Walmart/Great Value….) in PBST (PBS with 0.05% Tween-20) for 2 hours at room temperature. Primary antibody incubation with mouse anti-FLAG M2 (Sigma Aldrich, F1804) at 1 µg/ml and mouse anti-β-actin AC15 (Novus biologicals, NB600-501) at 1:5000 was performed in the blocking solution overnight at 4°C. Three washes in PBST were conducted following primary antibody incubation. Secondary antibody incubation consisted of HRP-conjugated goat anti-mouse IgG (Jackson ImmunoResearch,115-035-003) at 1:30,000 in blocking solution for 2 hours at room temperature. Chemiluminescent signal was developed using Pierce SuperSignal West Pico PLUS Chemiluminescent Substrate (Thermo Scientific, PI34577) and imaged on an Azure 600 imaging system. Using MetaMorph software (Version 7.8.0.0, Molecular Devices), band intensities were measured and normalized to β-actin, the loading control.

### Quantitative Immunofluorescence

HeLa EGFP-3xFLAG-dTAG-SKA1 cells were cultured on 22mm^2^ coverslips followed by simultaneous extraction and fixation in PHEM (60 mM Pipes, pH 6.9, 25 mM Hepes, 10 mM EGTA, 4 mM MgSO_4_) buffer with 1.5% paraformaldehyde and 0.5% Triton X-100 for 15 minutes at room temperature. Coverslips were blocked in 20% boiled normal goat serum (BNGS) in Mops buffered saline with 0.5% Triton X-100 (MBST) for 2 hours at room temperature. Primary antibody incubation was done in 5% BNGS/MBST overnight at 4°C and consisted of the following; mouse anti-FLAG M2 (Sigma Aldrich, F1804) at 0.5 µg/ml and human anti-centromere CREST (Cortex Biochem, CS1058) at 1:1500. Coverslips were washed three times in MBST followed by a secondary antibody incubation with FITC-conjugated goat anti-mouse IgG (Jackson ImmunoResearch,115-097-003) at 0.5 µg/ml and Alexa 647-conjugated goat-anti human IgG (Jackson ImmunoResearch,109-605-088) at 1:1000 for 2 hours at room temperature. DAPI was utilized to stain the DNA at 0.1 µg/ml. Coverslips were mounted in VECTASHIELD Vibrance Antifade Mounting Medium and imaged with MetaMorph software (RRID:SCR_002368) using a Zeiss Axioplan II epifluorescence microscope with oil immersion 100× (NA 1.4) objective and a Hamamatsu ORCA II camera (Hamamatsu Photonics). Fluorophores were excited and detected sequentially using the following filter sets: DAPI (387/440), FITC (485/525), and Cy5 (650/670). The DAPI channel allowed for the visualization of DNA, the FITC channel enabled the detection of FLAG staining, and the CY5 channel facilitated the detection of CREST. Metaphase cells were selected based on the morphology of the chromosomes in the DAPI channel. FLAG signal at kinetochores was quantified and normalized to CREST intensity to validate acute SKA1 depletion following dTAGV-1/13 addition.

### Live Cell Imaging

All cells were plated on multiwell coverslips at ∼30% confluence and allowed to adhere overnight prior to treatment. Cells were treated with DMSO (vehicle) or dTAG ligands (dTAGV-1 and dTAG-13,1µM each, co-administered) for 6 hours prior to live cell imaging. SPY650-DNA (Cytoskeleton, CY-SC501) was added at 0.5 µM to visualize the chromosomes. All live cell imaging was performed on a Nikon TiE microscope with a DS-Qi2 camera (Nikon Instruments), and a temperature and CO_2_ controlled Okolab environmental chamber. This was maintained at 37°C and 5% CO_2_. Time-lapse images for Figure 2 were acquired in 5-minute intervals (150 ms exposure, 3% Xcite, and 11.4 gain) for 24 hours using a 20x (N.A 0.75) air objective. Those taken for Figure 3A/B were done in 3-minute intervals (90 ms exposure, 3% Xcite, and 11.4 gain) for 24 hours with the same 20x (N.A 0.75) air objective. Images for Figure 3C/D were obtained in 12 second intervals (150 ms exposure, 3% Xcite, and 11.4 gain) for 30 minutes utilizing a 40x (N.A 0.6) air objective. Cells quantified in Figure 3C/D were monitored from prometaphase to metaphase to ensure that SKA-depleted cells did not undergo prolonged metaphase arrest prior to anaphase onset. Reversine (1 µM), an MPS1 inhibitor used to override the spindle checkpoint, was rapidly added to select wells to drive cells into anaphase.

### Classification of Mitotic Phenotypes

The following mitotic outcomes were classified as outlined here. Normal mitotic progression was defined as NEB to anaphase within the time equal to the mean of control cells plus 1.5 standard deviations, calculated separately for each biological replicate. Metaphase delay was defined for any cell with NEB to anaphase duration that exceeded this value but then underwent normal synchronous chromatid separation and anaphase. Cohesion fatigue was characterized by a prolonged metaphase arrest followed by the asynchronous separation and scattering of sister chromatids, visible as a loss of metaphase plate integrity and a lack of coordinated anaphase onset or mitotic exit. Cell death was scored when a cell-initiated mitosis but failed to successfully progress and demonstrated signs of apoptosis.

### Quantification and Statistical Analysis

GraphPad Prism (Version 11.2.0 for Windows, GraphPad Software, Boston, MA) was used to generate graphical illustrations and perform statistical analyses. For each condition, three independent biological replicates were completed in which each replicate was performed on an independent day using a distinct cell passage while ensuring that all drug stocks and treatment conditions remained consistent. Each replicate displayed in Figure 2B/C and Figure 3B contained 100 scored cells per condition. Figure 3C presents the data as the mean ± standard deviation of the change in distance of sister chromatid separation over time across three replicates. For Figure 3D, the speed of sister chromatid separation from anaphase onset to 80 seconds between the control and SKA depleted conditions was compared through a Mann Whitney U test, due to a lack of normal distribution in which a p-value of less than 0.05 was statistically significant.

## Notes

### Competing Interest Statement

The authors have declared no competing interest.

### Funding

- National Institute of General Medical Sciences: 5R35GM126980
- McCasland Foundation

