## Supplementary Figure Legends for "Functions of the SKA Protein Complex in Chromosome Movement and Cell Cycle Regulation in Mitosis"

### Supplementary Figure 1.

(A) XY plot demonstrating the change in distance of sister chromatids from anaphase onset to 108 seconds post anaphase onset under the outlined treatments across four biological replicates (replicate 1, n=9 for untreated, n=12 for MPS1 inhibition, and n=17 for MPS1 inhibition combined with dTAG drug; replicate 2, n=5 for untreated, n=11 for MPS1 inhibition, and n=12 for MPS1 inhibition combined with dTAG drug; replicate 3, n=8 for untreated, n=8 for MPS1 inhibition, and n=11 for MPS1 inhibition combined with dTAG drug; replicate 4, replicate 1, n=8 for untreated, n=9 for MPS1 inhibition, and n=11 for MPS1 inhibition combined with dTAG drug). Symbols denote each replicate. (B) XY plot demonstrating the change in distance of sister chromatids from anaphase onset to 300 seconds post anaphase onset under the outlined treatments across four biological replicates (replicate 1, n=9 for untreated, n=12 for MPS1 inhibition, and n=17 for MPS1 inhibition combined with dTAG drug; replicate 2, n=5 for untreated, n=11 for MPS1 inhibition, and n=12 for MPS1 inhibition combined with dTAG drug; replicate 3, n=8 for untreated, n=8 for MPS1 inhibition, and n=11 for MPS1 inhibition combined with dTAG drug; replicate 4, replicate 1, n=8 for untreated, n=9 for MPS1 inhibition, and n=11 for MPS1 inhibition combined with dTAG drug). Symbols denote each replicate.

### Supplementary Video 1. Loss of SKA function triggers cohesion fatigue

Timelapse fluorescence images of cells undergoing mitosis from nuclear envelope breakdown to its mitotic phenotype. Both cells contain the EGFP-3xFLAG-dTAG-SKA1 construct and were stained with SPY650-DNA to visualize chromatin. Images were acquired every 5 minutes for 24 hours. The left panel displays a cell with functional SKA protein (untreated) progressing from nuclear envelope breakdown to anaphase as expected. The right panel exhibits a SKA depleted cell undergoing a metaphase arrest followed by cohesion fatigue. Timestamps indicate elapsed time (minutes). Bar = 10 µm.

### Supplementary Video 2. SKA depletion minorly impacts sister chromatid separation following mitotic exit via MPS1 inhibition.

Timelapse images of metaphase cells stained with SPY650-DNA and imaged every 12 seconds. All cells contain the inserted EGFP-3xFLAG-dTAG-SKA1 construct. Left panel represents an untreated cell while the middle panel displays a SKA functional cell treated solely with Reversine to inhibit MPS1 and override the spindle checkpoint. Right panel displays a SKA depleted cell treated with both dTAG and Reversine. Robust and complete sister chromatid separation occurs in all cases and is not blocked by SKA1 depletion. SKA depleted cells undergo sister chromatid separation with a slightly reduced velocity. Numerals indicate elapsed time (seconds). Bar = 10 µm.
