## Supplementary figures and images for "Functions of the SKA Protein Complex in Chromosome Movement and Cell Cycle Regulation in Mitosis"

### Supplementary Figure 1

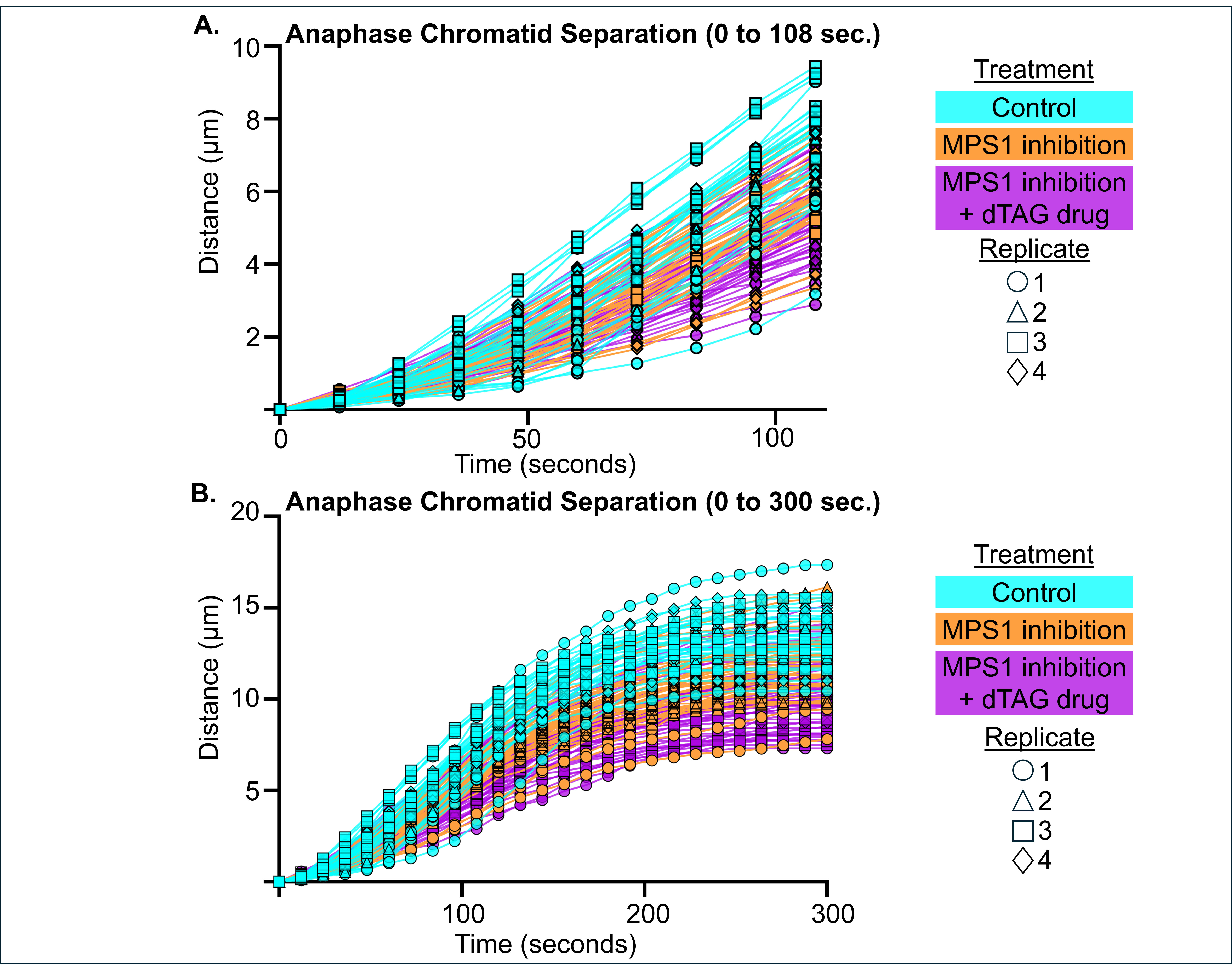
